# Separating µ-opioid receptor activity from hERG liability on the fentanyl scaffold

**DOI:** 10.64898/2026.12.18.775234

**Authors:** Eric N Jimenez-Vazquez, Anna J. Bryant, Emily Burgess, Saba Ghodrati, Rasha Hamoundi, Allyson A. May, Abhilasha Jain, Mengchi Li, Laurie K. Svoboda, Jessica P. Anand, David K. Jones

## Abstract

Fentanyl and its analogs (fentalogs) are widely used analgesic and anesthetic agents that act primarily at the µ-opioid receptor (MOR); however, their clinical utility is limited by adverse effects, including hERG1 block. Previous studies demonstrated that the basic piperidine nitrogen on fentanyl contributes to hERG1 blockade but is also a critical feature for MOR affinity. Here, we explored the effects of modifying the phenethyl pendant of the piperidine nitrogen (R1) on MOR and hERG1 activity. Consistent with previous work, changes to R1 minimally affected fentalog action on MOR. We then used molecular docking to predict the effect that these changes would have on drug binding in the hERG1 pore. Molecular docking predicted that the aromatic phenethyl pendant interacted with Y652 in hERG1 and that removing R1 aromaticity would reduce hERG1 block. We validated these predictions using whole-cell patch clamp recordings from HEK293 cells stably expressing hERG1a channels and human induced pluripotent stem cell-derived cardiomyocytes (hiPSC-CMs). In HEK293 cells stably expressing hERG1a, fentalogs with an aromatic group (sufentanil and carfentanil) exhibited hERG1 inhibition comparable to fentanyl, with IC50 values in the nanomolar range. In contrast, removal of the aromatic side chain (*N*-cyclohexylethyl norfentanyl, remifentanil, and norfentanyl) significantly reduced hERG1 blockade, with IC50 values in the micromolar range. This structure-activity relationship was preserved on native I_Kr_ recorded from hiPSC-CMs. Together, these findings delineate the structure-activity relationships of the fentanyl scaffold at hERG1 and MOR, providing a structurally guided framework to optimize fentalog MOR activity with reduced hERG1 liability.

## INTRODUCTION

Fentanyl and its clinically used analogs (fentalogs) are potent opioid agonists characterized by rapid onset and pharmacological properties that support their use in anesthesia and pain management (Scholz et al., 1996; Stanley, 2014; Vardanyan and Hruby, 2014; Wilhelm and Kreuer, 2008). These effects are mediated predominantly by activation of the µ-opioid receptor (MOR), a Gi/o-coupled GPCR that inhibits neuronal excitability and neurotransmitter release (Huang et al., 2015; Koehl et al., 2018; Raehal and Bohn, 2014). Despite their clinical utility, fentanyl and related compounds can produce serious adverse effects, including respiratory depression, disturbances of cardiac electrophysiology, and chest wall rigidity, commonly referred to as wooden chest syndrome (Arndt et al., 1984; Del Blanco Narciso et al., 2014; Rosal et al., 2021; Tschirhart et al., 2019; Wei et al., 2026). Although respiratory depression remains the principal cause of opioid-related mortality, increasing evidence suggests that many adverse effects of fentanyl involve molecular targets beyond MOR (Torralva et al., 2020; Torralva and Janowsky, 2019; Wei et al., 2026). Among the most clinically relevant unintended targets of therapeutic compounds is the hERG1 potassium channel. Encoded by *KCNH2*, hERG1 conducts the rapid delayed rectifier potassium current, I_Kr_, (Curran et al., 1995; Sanguinetti et al., 1995; Trudeau et al., 1995; Vandenberg et al., 2012). hERG1 inhibition is the primary cause of acquired long QT syndrome and predisposes patients to both cardiac arrhythmia and sudden cardiac death (Redfern et al., 2003; Roden, 2016; Sager et al., 2014). Consequently, evaluating hERG1 liability has become central to preclinical cardiac safety assessment (Redfern et al., 2003; Sager et al., 2014). Fentanyl inhibits hERG1 channels expressed in heterologous systems and native I_Kr_ recorded from human stem cell-derived cardiomyocytes (Katchman et al., 2002; Mondéjar-Parreño et al., 2025; Tschirhart et al., 2019; Tschirhart and Zhang, 2020). Although it has not been directly studied, the high structural similarity between fentanyl derivatives (fentalogs) suggests that hERG1 inhibition would be comparable across known fentanyl derivatives.

Previous studies have suggested that fentanyl’s piperidine nitrogen is a key feature underlying hERG1 inhibition (Del Vecchio et al., 2019; Fernandez et al., 2004; Garrido et al., 2020; Tschirhart et al., 2019; Wang et al., 2016). However, this basic nitrogen also forms a key interaction with Asp149 in the MOR and is a significant determinant of MOR affinity, making it an unsuitable target to minimize hERG1 liability. It has been previously reported that manipulating the aromatic phenethyl (Figure 1; R1) substituent of the fentanyl piperidine group minimally affects MOR activity (Anand et al., 2024; Eshleman et al., 2020; Vardanyan and Hruby, 2014). Further, aromatic sidechains of small molecules are known to interact directly with Tyr652 and Phe656 of the hERG1 pore and promote channel block (Kudaibergenova et al., 2020; Perry et al., 2006; Vandenberg et al., 2017; Zhang et al., 2014). Thus, the R1 substituent may represent a modifiable target for reducing hERG1 liability without compromising MOR activity.

**Figure 1.**
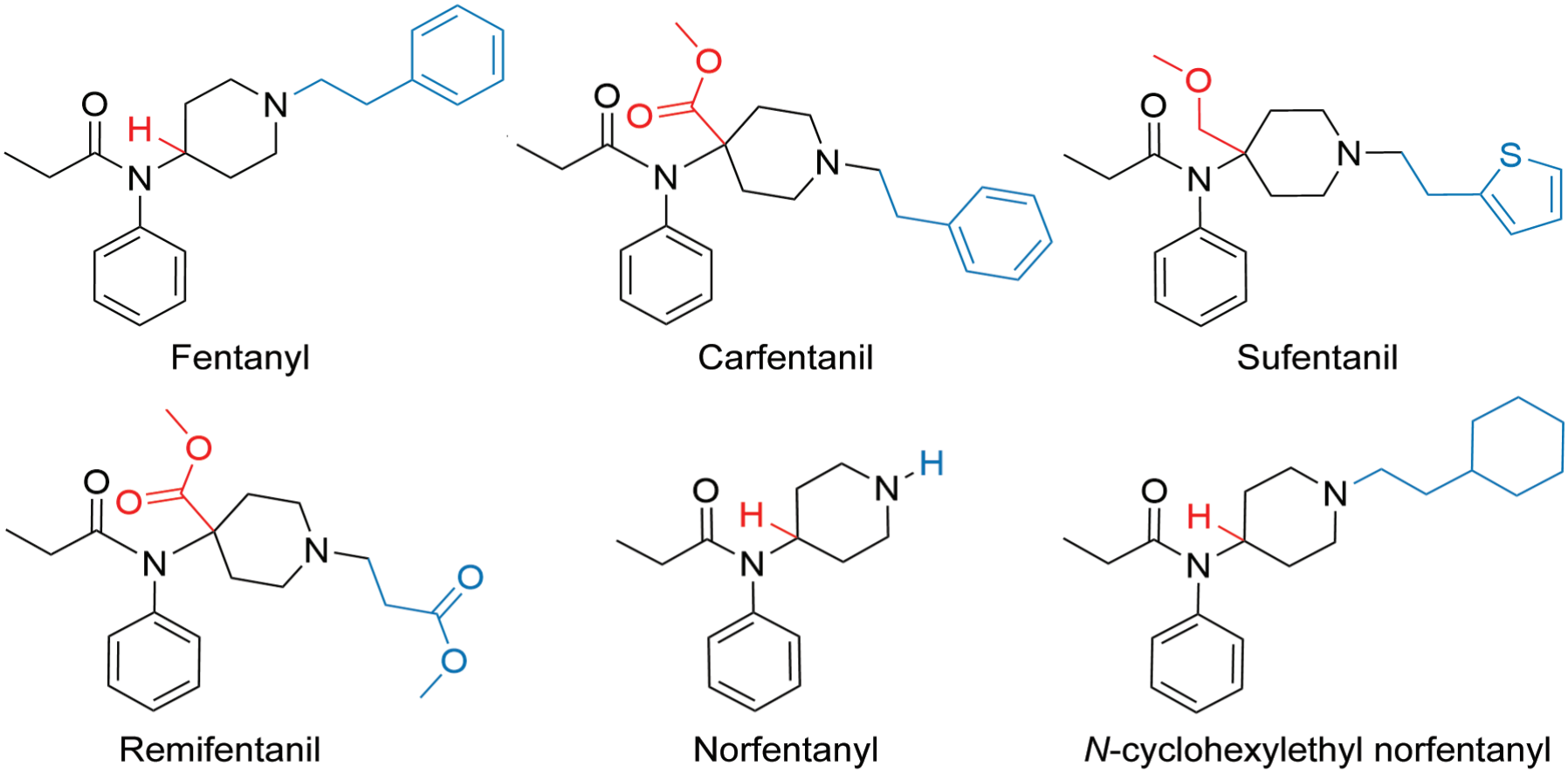
Chemical structures of fentanyl and its fentalogs. Figure 1. Chemical structures of fentanyl and examined fentalogs. R1 sidechains are highlighted in blue. R2 sidechains are highlighted in red. The fentanyl scaffold is shown in black.

Here, we measured hERG1 current inhibition by fentanyl and a series of fentalogs with modifications to R1, including a newly developed fentalog, *N*-cyclohexylethyl norfentanyl, to test the hypothesis that aromaticity of R1 contributes to hERG block. In silico analyses suggested that disrupting the aromaticity of R1 would minimize hERG1 block while retaining MOR activity. We then validated these predictions with functional recordings of MOR in CHO cells, as well as patch-clamp recordings of hERG1 currents in HEK293 cells and native I_Kr_ from human induced pluripotent stem cell-derived cardiomyocytes (hiPSC-CMs). Together, these complementary approaches map the molecular determinants of hERG1 inhibition by fentanyl and its derivatives, providing a structural framework for further optimization of the fentanyl scaffold.

## RESULTS

Fentanyl inhibits hERG1 in the nanomolar range, but the effects of its clinically relevant derivatives on hERG1 current have not been explored. Additionally, structure–activity relationship studies have shown that MOR affinity can be retained in fentalogs with modifications to the R1 substituent of the piperidine nitrogen (Anand et al., 2024; Eshleman et al., 2020; Hassanien et al., 2020). We thus sought to characterize hERG1 inhibition by a series of fentalogs with modifications to R1, including the novel analog *N*-cyclohexylethyl norfentanyl.

### R1 modifications have minimal impact on MOR pharmacology

To investigate the contribution of R1 on MOR affinity, we examined fentanyl and a series of four known fentalogs: carfentanil, sufentanil, remifentanil, and norfentanyl, as well as the novel compound, *N*-cyclohexylethyl norfentanyl. Each fentalog contained the same fentanyl scaffold but with distinct modifications at either the R1 or R2 positions (Fig. 1). Fentanyl, carfentanil, and sufentanil all have aromatic R1 groups, whereas remifentanil, norfentanyl, and *N*-cyclohexylethyl norfentanyl do not. Carfentanil is identical to fentanyl except for the addition of a methyl propionate ester at R2. Sufentanil has an aromatic thiophene at R1 and a methoxymethyl at R2. Remifentanil has methyl propionate ester groups at both R1 and R2. We custom synthesized *N*-cyclohexylethyl norfentanyl to directly test the contribution of R1 aromaticity in hERG1 inhibition. *N*-cyclohexylethyl norfentanyl features only one structural difference from fentanyl, a saturated cyclohexyl group in place of the aromatic phenyl group at R1, allowing for direct measure of the impact of aromaticity at R1 in MOR and hERG1 activity. Norfentanyl, a metabolite and precursor of fentanyl, has a hydrogen R1 group.

We established each compound’s basic MOR activity in CHO cells stably expressing the MOR. With the exception of norfentanyl, all analogs tested displayed agonist activity and nanomolar potency at MOR (Fig. 2A, Table 1), demonstrating that modifications at this position were generally tolerated. Importantly, our novel fentalog, *N*-cyclohexylethyl norfentanyl, displayed comparable MOR activity as the other clinically relevant fentalogs. As expected, norfentanyl, which has a hydrogen in the R1 position and lacks an aliphatic group, did not bind to or stimulate MOR up to 10 µM. These results demonstrate that fentalog activity at the MOR is retained across an array of R1 modifications. We also characterized the antinociceptive activity of *N*-cyclohexylethyl norfentanyl using the mouse warm water tail withdrawal assay, which displayed full agonist activity in vivo, albeit right-shifted relative to fentanyl (Fig. 2B).

**Figure 2.**
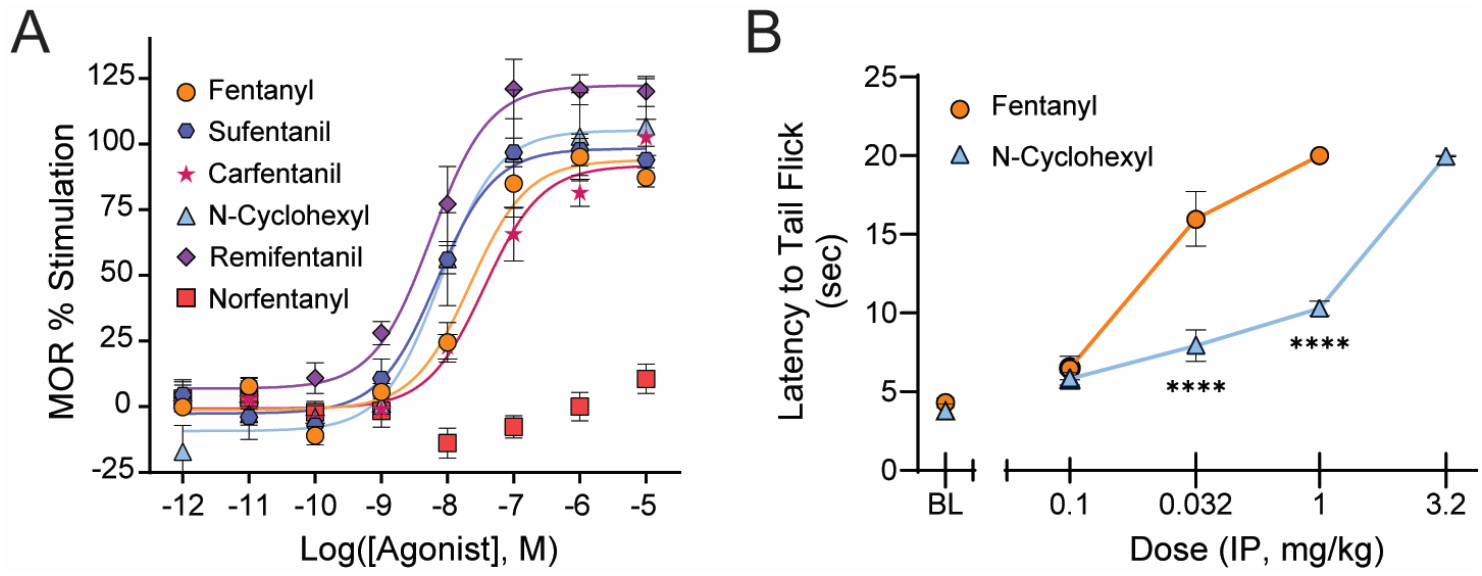
Fentalog activity at the MOR. (A) MOR stimulation in the GTPγS assay by fentanyl (orange circles), sufentanil (blue hexagons), carfentanil (red stars), *N*-cyclohexylethyl norfentanyl (blue triangles), remifentanil (purple diamonds), and norfentanyl (red squares). MOR stimulation is normalized to 10 μM DAMGO, a MOR standard agonist, and plotted as a function of concentration, n = 3. (B) Antinociception in the warm water tail withdrawal assay is retained in *N*-cyclohexylethyl norfentanyl. Latency to tail flick plotted as a function of dose for fentanyl (orange circles) and *N*-cyclohexylethyl norfentanyl (blue triangles), n = 6 (CD-1 mice; 3M, 3F). Fentanyl and N-cyclohexylethyl norfentanyl displayed a dose-dependent increases in the latency to tail flick. Data are presented as mean ± SEM. **** p < 0.0001.

**Table 1.** µ-Opioid Receptor Pharmacology. *In vitro* affinity and selectivity data from competition binding assays, performed in CHO cells overexpressing a single opioid receptor type. [3H] diprenorphine (0.2-0.3 nM) was used as the labeled ligand. In vitro agonist activity data were obtained using the [35S]GTPγS binding assay. Agonist activity is represented as percent maximal stimulation relative to standard agonist at 10 μM DAMGO. All values are expressed as the mean ± SEM of three separate assays performed in duplicate. dnb = does not bind, dns = Less than 15% stimulation at 10 μM.

| **Compound** | ***K*<sub>i</sub> (nM)** | **% Stimulation** | **EC<sub>50</sub> (nM)** |
|---|---|---|---|
| Fentanyl | 1.6 ± 0.4 | 91 ± 4 | 27 ± 6 |
| Carfentanil | 0.1 ± 0.04 | 99 ± 9 | 0.6 ± 0.2 |
| Sufentanil | 0.5 ± 0.08 | 94 ± 2 | 6.0 ± 1.5 |
| Remifentanil | 5.1 ± 0.5 | 125 ± 5 | 36 ± 8 |
| *N*-cyclohexylethyl norfentanyl | 5.9 ± 0.9 | 120 ± 13 | 7 ± 1 |
| Norfentanyl | dnb | dns | dns |

### Aromatic character of R1 promotes interactions within the hERG1 drug-binding cavity

High affinity hERG1 blockers bind within the channel’s central pore cavity, where interactions with aromatic residues of the S6 helices from each subunit contribute to channel recognition and current inhibition (Durdagi et al., 2010; Fernandez et al., 2004; Mitcheson et al., 2000; Perry et al., 2006).

To examine the potential impact of R1 aromaticity on hERG1 binding, we performed molecular docking of each fentalog within the cryo-EM structure of the astemizole-bound hERG1 channel (PDB 8ZYO) (Asai et al., 2021). The piperidine nitrogen of each fentalog formed a hydrogen bond with the hydroxyl group of S624, and a cation-*π* interaction with Y652 of hERG1 (Fig. 3). These results are consistent with previous studies of fentanyl (Wei et al., 2026) and other hERG1 blockers within the hERG1 binding cavity (Asai et al., 2021; Miyashita et al., 2024). The R1 phenyl group of fentanyl formed an edge-face *π*-*π* interaction with Y652 of the subunit opposite to the S624 hydrogen bond (Fig. 3). A similar interaction and orientation was observed with the R1 thiophene of sufentanil and the R1 phenyl of carfentanil (Fig. 3B). The R1 moieties of remifentanil, *N*-cyclohexylethyl norfentanyl, and norfentanyl, which all lack aromatic character, did not form a *π*-*π* interaction with Y652 (Fig. 3B). These data suggest that remifentanil, *N*-cyclohexylethyl norfentanyl, and norfentanyl will have lower affinity for hERG1 than fentalogs with aromatic R1 groups. The R2 groups of sufentanil and carfentanil displayed hydrophobic interactions within the hERG1 pore but did not change molecule orientation within the binding cavity compared with fentanyl (Fig. 3B).

**Figure 3.**
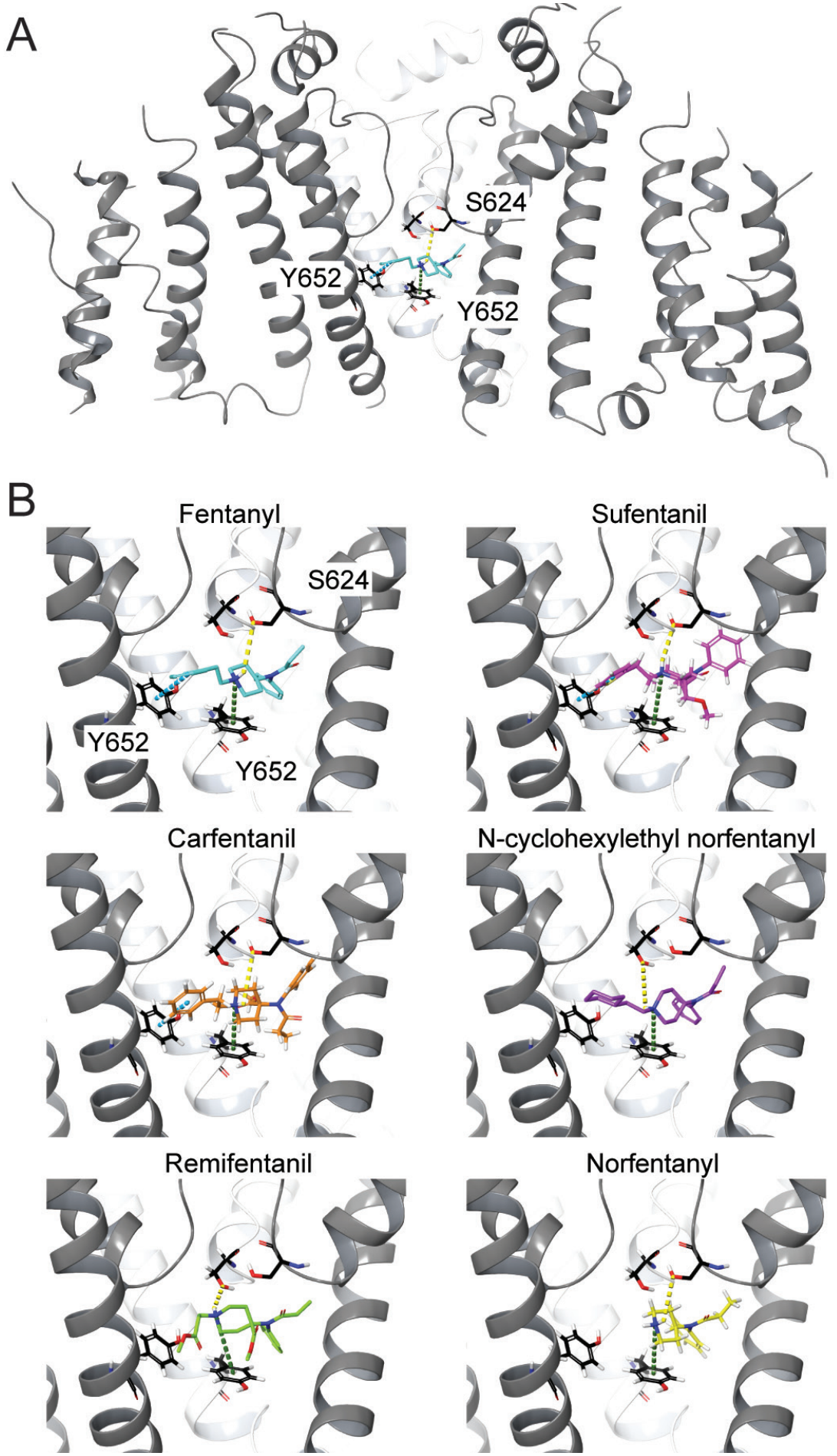
Molecular docking of compounds in the central hERG1 pore cavity. (A) Predicted binding pose for fentanyl in the hERG1 cavity (PDB ID 8ZYO). (B) Close up view of fentanyl (cyan), sufentanil (magenta), carfentanil (orange), *N*-cyclohexylethyl norfentanyl (purple), remifentanil (green), and norfentanyl (yellow). Hydrogen bonds are depicted with dashed yellow lines, *π*-cation interactions depicted with dashed green lines, and *π*-*π* interactions depicted with dashed cyan lines.

We next mapped the electrostatic surface potential of fentanyl and *N*-cyclohexylethyl norfentanyl (Fig. 4). The map highlights the *π* electron density of the aromatic phenyl ring of fentanyl. (Fig. 4A). In contrast, the saturated cyclohexyl ring of *N*-cyclohexylethyl norfentanyl lacks the delocalized *π* electron density of fentanyl. This prevents the formation of a *π*-*π* interaction with Y652 (Fig. 4B). Collectively, the in silico data in Figures 3 and 4 support the hypothesis that removing R1 aromaticity weakens hERG1 interactions and inhibition.

**Figure 4.**
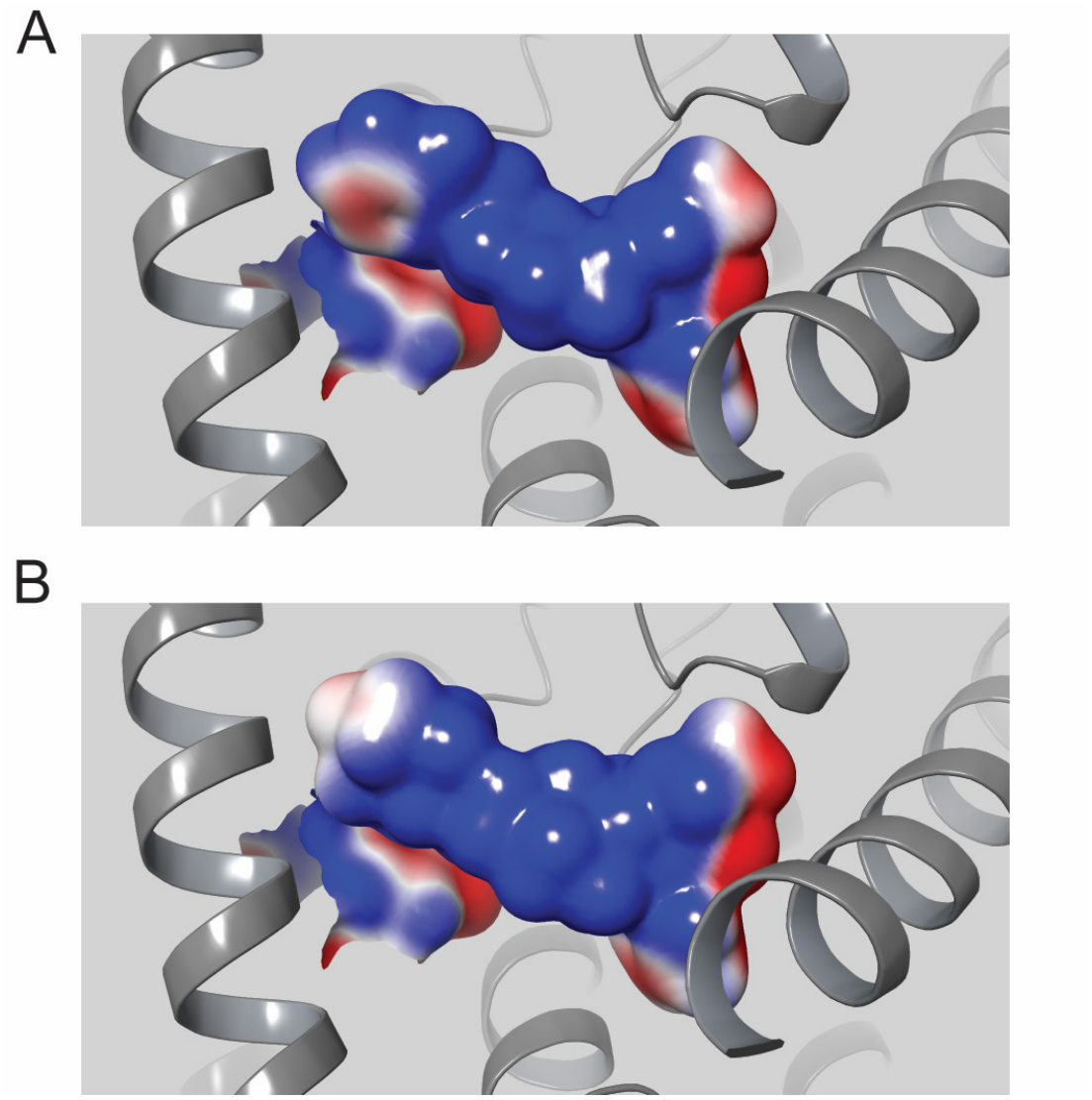
A Electrostatic potential of fentalogs docked in the hERG1 pore. Fentanyl (A) and *N*-cyclohexylethyl norfentanyl (B) highlighting their interactions with the aromatic side chain of Y652. Colors are assigned based on a red to blue gradient where red represents lower electrostatic potential and blue represents higher electrostatic potential.

### R1 aromaticity promotes hERG1 inhibition in HEK293 cells

Molecular docking suggested that R1 aromaticity promotes hERG1 block by fentanyl and its analogs. To test this prediction, we recorded membrane currents from HEK293 cells stably expressing the primary pore-forming hERG1 subunit, hERG1a, following extracellular perfusion of fentanyl and each of the five fentalogs (Fig. 5).

**Figure 5.**
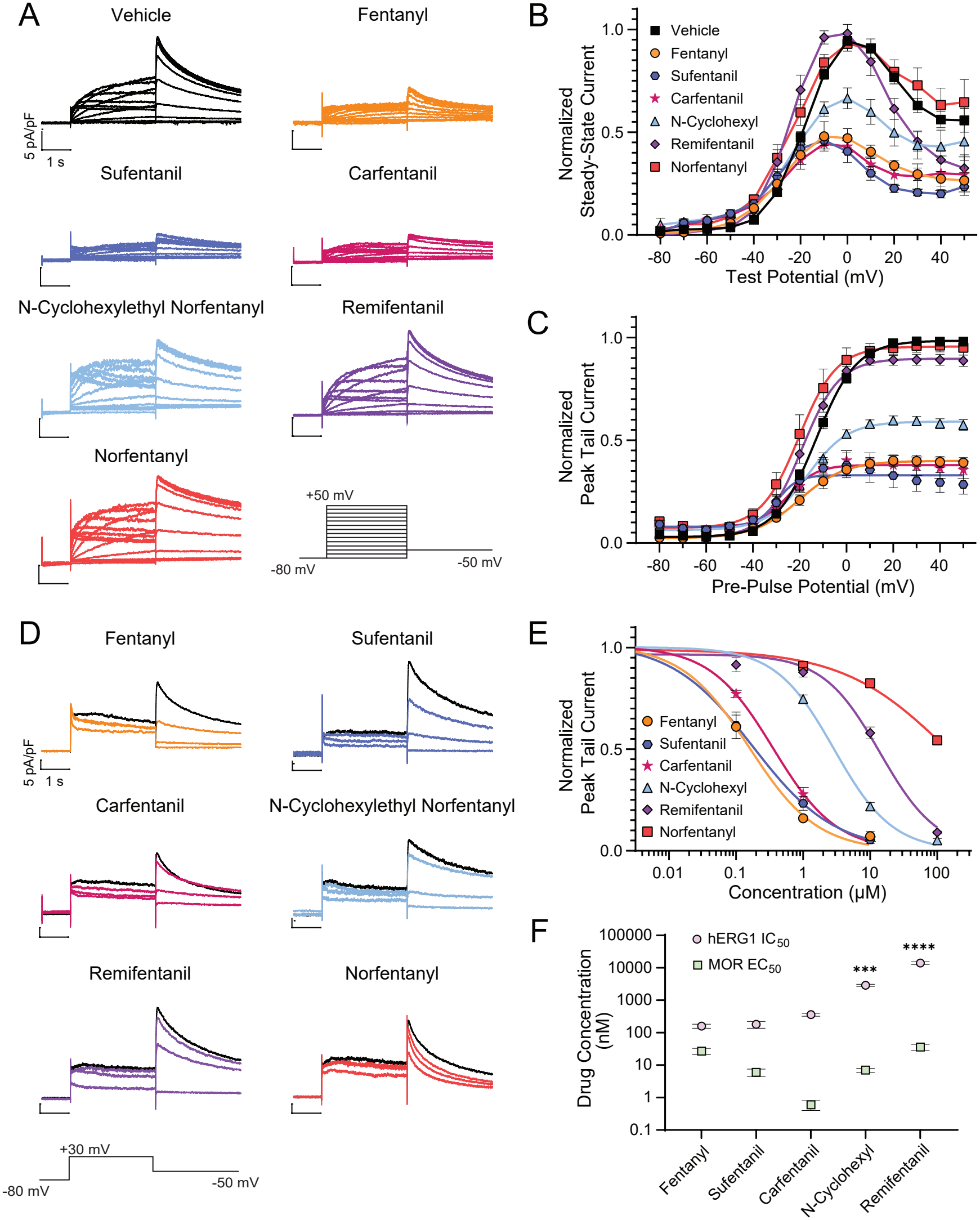
R1 aromaticity predicts hERG1a inhibition by fentanyl derivatives. (A) Sample traces of membrane currents recorded from HEK293 cells stably expressing hERG1a. Cells were perfused in vehicle (black) or 1 µM of either fentanyl (orange), sufentanil (dark blue), carfentanil (magenta), *N*-cyclohexylethyl norfentanyl (light blue), remifentanil (purple), or norfentanyl (red). Pulse protocol used is shown in the inset. (B) Steady-state current normalized to vehicle controls and plotted as function of test potential for cells recorded as in “A”. (C) Peak tail current normalized to vehicle controls, plotted as a function of pre-pulse potential, and fitted with a Boltzmann function for cells recorded as in “A”. (D) Sample traces recorded during perfusion of increasing concentrations of fentanyl (orange), sufentanil (dark blue), carfentanil (magenta), *N*-cyclohexylethyl norfentanyl (light blue), remifentanil (purple), or norfentanil (red). (E) Normalized peak tail current recorded as in “D”, plotted as a function of drug concentration, and fitted with a Hill equation. (F) IC_50_ values calculated from data plotted in “E” and MOR EC_50_ values derived from fits in Figure 2A. Data are presented as mean ± SEM. \**p* < 0.0001 compared to fentanyl. n ≥ 5.

The effects of fentanyl and norfentanyl were consistent with previous reports. At 1 µM, fentanyl inhibited steady-state and tail hERG1a currents by 49.4% ± 2.6% and 59.8% ± 2.7%, respectively, whereas 1 µM norfentanyl did not significantly inhibit steady-state or tail hERG1a currents. Additionally, they both displayed dose-dependent inhibition of hERG1a current, but with distinct IC_50_ values (0.16 ± 0.02 µM and 147.00 ± 21.15 µM, respectively). These data reproduce previously reported effects of fentanyl and norfentanyl on hERG1 currents recorded in HEK293 cells (Fig. 5A–C) (Katchman et al., 2002; Tschirhart and Zhang, 2020; Wei et al., 2026).

We then recorded hERG1a currents in the presence of the four previously uncharacterized fentalogs: sufentanil, carfentanil, remifentanil, and the novel analog *N*-cyclohexylethyl norfentanyl. All four fentalogs displayed dose-dependent inhibition of steady-state and tail hERG1a currents. Fentalogs with aromatic R1 substituents (sufentanil and carfentanil) displayed hERG1a current inhibition comparable to fentanyl, with IC_50_ values in the nanomolar range, 0.18 ± 0.04 µM and 0.36 ± 0.04 µM, respectively (Fig. 5D–F). In contrast, the fentalogs that lacked an aromatic substituent at R1, *N*-cyclohexylethyl norfentanyl and remifentanil, displayed IC_50_ values in the micromolar range, 2.89 ± 0.20 µM and 14.03 ± 1.41 µM, respectively (Fig. 5D–F). Figure 5F plots both hERG1 IC_50_ and MOR EC_50_ for each drug in order of R1 structural homology. These data demonstrate that removing aromaticity at R1 (*N*-cyclohexylethyl norfentanyl) reduces hERG1 inhibition with minimal changes in MOR potency and thus increases the relative safety margin, compared to fentanyl (Fig. 5F). Changes at the R2 position of carfentanil, sufentanil, and remifentanil did not correlate with hERG1 current inhibition, showing that MOR activity and hERG1 inhibition are dissociable.

### Native I_Kr_ recapitulates aromaticity-dependent inhibition

Native cardiac hERG1 channels are heterotetramers with both hERG1a and hERG1b subunits (Jones et al., 2014; Jones et al., 2004; Larsen and Olesen, 2010; London et al., 1997; McPate et al., 2009). hERG1b accelerates I_Kr_ kinetics and modifies hERG1 susceptibility to drug block (Abi-Gerges et al., 2011; El Harchi A, 2018; Goversen et al., 2019; Tschirhart and Zhang, 2020), thus recombinant hERG1a homomeric channels may not fully recapitulate native cardiac I_Kr_ pharmacology. I_Kr_ recorded from hiPSC-CMs is a reliable surrogate of native cardiac I_Kr_ (Tschirhart et al., 2019; Ukachukwu et al., 2023). To determine whether the structure-activity relationship observed in HEK293 cells expressing hERG1a is retained by native I_Kr_, we recorded fentalog inhibition of native IKr from hiPSC-CMs by fentanyl, *N*-cyclohexylethyl norfentanyl, and remifentanil (Fig. 6). The inhibitory effects on native I_Kr_ by the selected compounds closely paralleled those observed in HEK293 cells. At 1 µM fentanyl, *N*-cyclohexylethyl norfentanyl, and remifentanil inhibited tail I_Kr_ by 61.1% ± 2.3%, 40% ± 2.1%, and 16.4% ± 2.5%, respectively, compared to vehicle controls. These effects were observed on tail currents recorded during an I/V protocol (Fig. 6A,B) and a pulse train protocol (Fig. 6C,D). Collectively, these data validate the structure-activity relationship observed in HEK293 cells stably expressing hERG1a.

**Figure 6.**
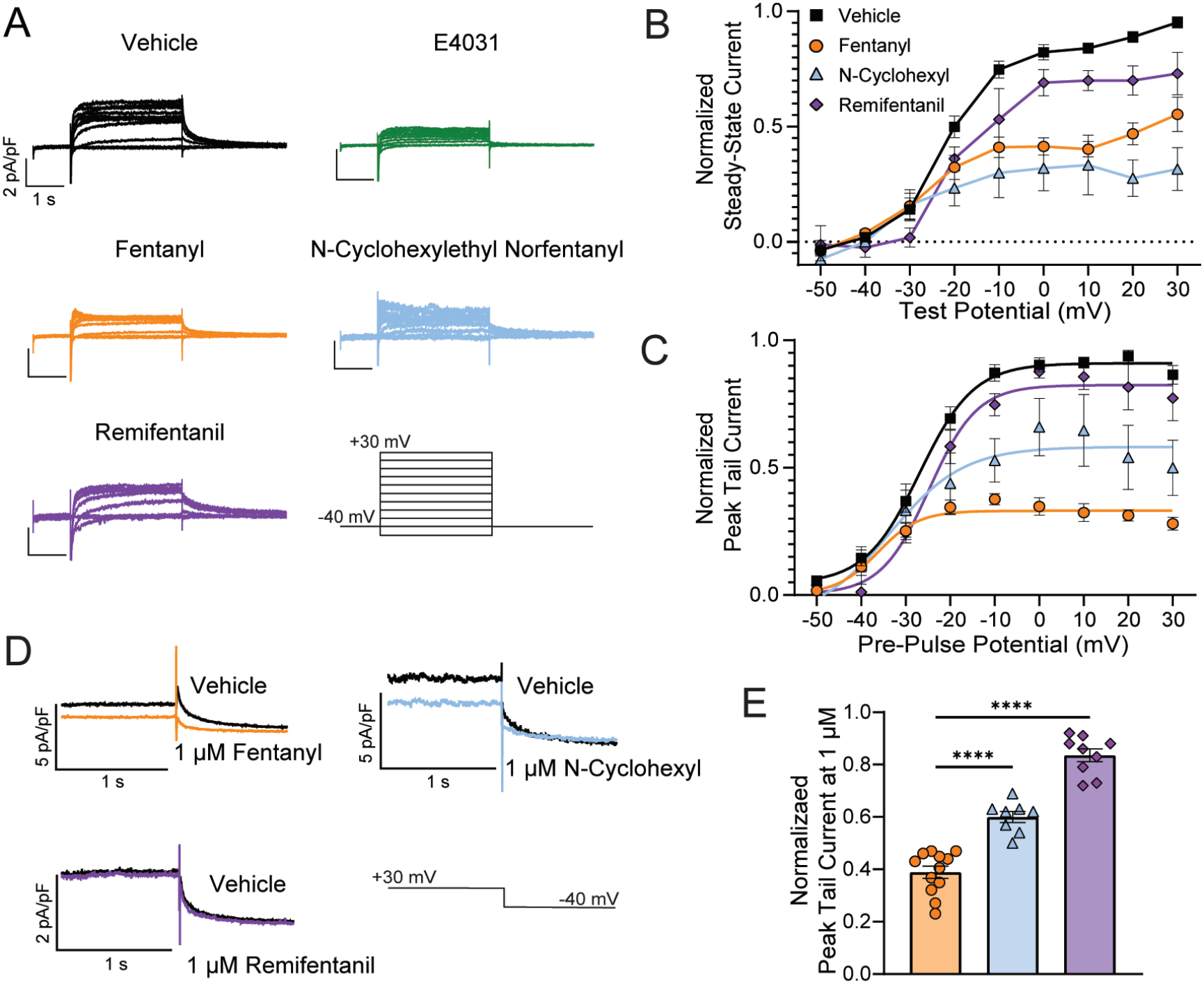
R1 aromaticity predicts I _Kr_ inhibition by fentanyl derivatives. (A) Representative I_Kr_ recordings recorded in the presence of vehicle, fentanyl (orange), N-cyclohexylethyl norfentanyl (light blue), or remifentanil (purple). Pulse protocol used is depicted at bottom right. (B) Steady-state I_Kr_ normalized to vehicle controls and plotted as a function of test potential. Cells were perfused in vehicle followed by 1 µM fentanyl, cyclohexyl fentanyl, or remifentanil. (C) Tail I_Kr_ normalized to vehicle controls, plotted as a function of pre-pulse potential, and fitted with a Boltzmann function. Cells were perfused in vehicle followed by 1 µM fentanyl, *N*-cyclohexylethyl norfentanyl, or remifentanil. (D) Sample I_Kr_ traces recorded from hiPSC-CMs perfused in vehicle or 1 µM fentanyl (orange), *N*-cyclohexylethyl notfentanyl (light blue), or remifentanil (purple) using the pulse train protocol displayed at the bottom. (E) Bar graph depicting peak tail I_Kr_ in the presence of 1 µM drug with the pulse train protocol in “D”. Data are presented as mean ± SEM. Two-way ANOVA. \*\*\*\**p* < 0.0001. n ≥ 5.

## DISCUSSION

Although fentanyl remains a widely used therapeutic (Huang et al., 2015; Koehl et al., 2018; Scholz et al., 1996; Stanley, 2014), its use can be limited by off-target effects that include hERG1 inhibition associated with both cardiac and skeletal muscle dysfunction (Tschirhart et al., 2019; Tschirhart and Zhang, 2020; Wei et al., 2026). The present study reaffirms that MOR agonist activity by fentalogs is minimally dependent on the aromaticity of the R1 piperidine group. Our in silico modeling suggested that the aromatic R1 of fentanyl, carfentanil, and sufentanil formed a *π*-*π* interaction with the aromatic Y652 of hERG1. Fentalogs with non-aromatic R1 groups did not form this interaction with Y652, supporting the hypothesis that hERG1 blockade is reduced in the absence of R1 aromaticity. Fentalog inhibition of hERG1a currents recorded from HEK293 cells and native I_Kr_ recorded from hiPSC-CMs validated this prediction. These data indicate that the structural determinants governing MOR and hERG1 pharmacology are dissociable, thereby providing a structural framework for the rational design of fentalogs with reduced hERG1 liability but preserved MOR pharmacology.

Our findings expand the current understanding of the structural basis of hERG1 blockade by fentanyl and its derivatives. Previous work mapped the fentanyl binding pocket in hERG1 (Tschirhart et al., 2019) and implicated fentanyl’s piperidine nitrogen and phenylethyl group as major constituents of hERG1 channel inhibition (Wei et al., 2026). We used in silico modeling to develop a rationale for the functional differences among the fentalogs at hERG1. While all fentalogs bound in the same relative orientation, only those with aromatic R1 groups formed a predicted *π*-*π* interaction with Y652. These findings are consistent with a model in which aromatic substituents contribute to favorable interactions within the hERG1 binding pocket (Fernandez et al., 2004; Vandenberg et al., 2017; Wang and MacKinnon, 2017).

To examine the importance of R1 aromaticity, we designed and synthesized *N*-cyclohexylethyl norfentanyl, an analog whose only difference from fentanyl is saturation of the R1 group. *N*-cyclohexylethyl norfentanyl demonstrated substantially lower channel block relative to fentanyl, supporting the hypothesis that R1 aromaticity is a contributor to hERG1 liability, with minimal impact on MOR activity. Similarly, remifentanil shows weak hERG1 inhibition and does not have an aromatic R1 substituent but instead contains an ester, while remaining a potent MOR agonist. It is worth noting, the pharmacokinetic profile of remifentanil differs substantially from that of fentanyl, including rapid esterase-mediated metabolism and a short context-sensitive half-time (Wilhelm and Kreuer, 2008). This distinction is important when considering the translational significance of the present findings because the clinical electrophysiological effects of remifentanil cannot be inferred solely from its intrinsic hERG1 potency. Importantly, the variation in potency observed among the included fentalogs indicates that while the aromatic character of R1 is a feature of hERG1 liability, it does not provide a complete prediction of off-target liability.

The structure-activity relationship identified in recombinant hERG1a channels was recapitulated for the selected analogs tested in hiPSC-CMs. Although the magnitude of fentanyl inhibition differed from a previous report (Tschirhart et al., 2019; Tschirhart and Zhang, 2020), differences in channel subunit composition, recording conditions, and experimental model could contribute to this quantitative variation. Native I_Kr_ in hiPSC-CMs reflects the contribution of hERG1a and hERG1b subunits, with their relative abundance influencing channel kinetics and pharmacological sensitivity, alongside accessory proteins that regulate channel localization, stability, and kinetics (Goversen et al., 2019; Jones et al., 2014; Ukachukwu et al., 2025). The relative abundance of hERG1 subunits has been shown to be susceptible to hiPSC-CM culture conditions and maturity state (Ukachukwu et al., 2023). As fentanyl inhibition of hERG1 is sensitive to hERG1b levels (Tschirhart and Zhang, 2020), this could explain differences in I_Kr_ inhibition in this study and previous works. Nevertheless, the relative rank order of inhibition across the selected fentalogs was preserved in both experimental systems, supporting the conclusion that the aromatic character of R1 drives hERG1 inhibition by fentanyl and its derivatives.

The range of hERG1 inhibitory potencies across the examined fentalogs may have implications for cardiac safety margins; however, hERG1 inhibition alone cannot establish clinical proarrhythmic risk. Translation of in vitro hERG1 inhibition to clinical cardiac risk depends on factors including unbound drug exposure, pharmacokinetics, metabolism, and activity at other cardiac ion channels (Redfern et al., 2003; Roden, 2016; Sager et al., 2014). Furthermore, chronic opioid exposure can lead to pharmacological tolerance, potentially contributing to dose escalation to achieve comparable pharmacological effects (Morgan and Christie, 2011; Nunes et al., 2024). In addition, individuals with reduced repolarization reserve, including those with congenital long QT syndrome or genetic alterations affecting other repolarizing currents, may exhibit increased susceptibility to drug-induced I_Kr_ inhibition (Roden, 2006; Roden, 2008). Further, opioid-associated hypoxia and electrolyte or acid-base disturbances may alter susceptibility to hERG1 inhibition (Tschirhart and Zhang, 2020). Therefore, the present findings should be interpreted as identifying a structural strategy for reducing intrinsic hERG1 liability rather than demonstrating reduced arrhythmogenic or cardiotoxic risk.

Recent work has implicated inhibition of EAG/ERG-family potassium channels in the development of fentanyl-induced chest wall rigidity, or wooden chest syndrome (Wei et al., 2026). Although the specific ERG channel targets and molecular mechanisms responsible for this phenomenon remain to be fully defined, this study suggests that the effects of hERG1 mediated toxicity are likely not limited to cardiac tissue. Reduced hERG1 inhibition will thus benefit not just the heart, but the brain and any other tissues where hERG1, and its homologous hERG2 and hERG3, are expressed.

The most significant implication of this study is that the molecular features governing MOR activation and hERG1 inhibition are dissociable, identifying a distinct mechanism to improve the therapeutic index for fentanyl derivatives. Indeed, carfentanil has a wide therapeutic index between MOR activity and hERG1 inhibition. However, this is attributable to the methyl propionate ester at R2 that increases MOR potency into the subnanomolar range. As an ultrapotent MOR agonist, carfentanil produces lethal on target respiratory depression and is therefore not used as an analgesic in humans. Our work herein reaffirms that that MOR affinity is preserved across an array of R1 moieties (Anand et al., 2024; Eshleman et al., 2020; Hassanien et al., 2020). This work exploits this to demonstrate that modifications to the fentanyl scaffold at R1 can minimize off-target hERG1 block while maintaining MOR activity within a clinically relevant range.

## CONCLUSION

By characterizing hERG1 inhibition across fentalogs, the work herein identified R1 aromaticity as a key determinant of hERG1 inhibition by fentanyl, and additional clinically relevant fentalogs: carfentanil, sufentanil, and remifentanil. In addition, the novel fentalog *N*-cyclohexylethyl norfentanyl was synthesized to further probe the importance of the aromaticity of R1 and was found to support the hypothesis. Thus, the present findings refine the existing model of fentanyl–hERG1 interactions and provide a path for the design of safer MOR therapeutics.

## MATERIALS AND METHODS

### Compounds

Fentanyl analogs were purchased from Cayman Chemical (fentanyl, sufentanil, carfentanil, remifentanil, norfentanyl. *N*-cyclohexylethyl norfentanyl was custom synthesized by Cayman Chemical (now commercially available). Naloxone HCl and DAMGO [D-Ala2, *N*-MePhe4, Gly-ol]-enkephalin) were purchased from Millipore Sigma (Rockville, MD, USA). All tissue culture reagents were purchased from Gibco Life Sciences (Grand Island, NY, U.S.), Fisher Scientific (Hudson, NH, USA), or Sigma-Aldrich (St. Louis, MO, USA) unless otherwise noted. Radiolabeled ligands were purchased from Revvity (Waltham, MA, USA). 10 mM stock solutions were prepared in DMSO and stored at -20°C. On the day of the experiment, compounds were diluted to the indicated final concentrations in extracellular recording solution.

### Chinese Hamster Ovary Cells

Chinese hamster ovary (CHO) cells stably expressing the human µopioid receptor (MOR) were used for competition binding and GTPγ35S assays. The MOR were generously provided by Dr. Lawrence Toll (Toll et al., 1998). Cells were grown to confluence at 37 ºC in 5% CO_2_ in Dulbecco’s Modified Eagle’s Medium: F12 Ham (1:1 mixture) containing 10% v/v fetal bovine serum and 5% v/v penicillin/ streptomycin. 0.4 mg/mL geneticin was used as a selection agent.

Membranes were prepared by washing confluent cells three times with ice cold phosphate-buffered saline (0.9% NaCl, 0.61 mM Na2HPO4, 0.38 mM KH2PO4, pH 7.4). Cells were detached from the plates by incubation in warm harvesting buffer (20 mM HEPES, 150 mM NaCl, 0.68 mM EDTA, pH 7.4) and pelleted by centrifugation at 200xg for 3 min. The cell pellet was suspended in ice-cold 50 mM Tris-HCl buffer, pH 7.4 and homogenized with a Tissue Tearor (Biospec Products, Inc, Bartlesville, OK, USA) for 20 sec at setting 4. The homogenate was centrifuged at 20,000xg for 20 min at 4 ºC, and the pellet was re-homogenized in 50 mM Tris-HCl pH 7.4 with a Tissue Tearor for 10 s at setting 2, followed by centrifugation. The final pellet was resuspended in 50 mM Tris-HCl pH 7.4 and frozen in aliquots at -80 ºC. Protein concentration was determined via Pierce BCA protein assay kit using bovine serum albumin as the standard.

### Radioligand Competition Binding Assays

Assays were performed using competitive displacement of 0.2 nM [3H]diprenorphine (250 µCi, 1.85TBq/mmol) by the test fentalog from membrane preparations stably expressing a single type of human opioid receptor. The assay mixture, containing membranes (10-20 μg protein/ well) in 50 mM Tris-HCl buffer (pH 7.4), [3H]diprenorphine, and various concentrations of test fentalog, was incubated on a shaker at room temperature for 1 h to allow binding to reach equilibrium. The samples were filtered through Whatman GF/C filters and washed three times with 50 mM Tris-HCl buffer (pH 7.4). The radioactivity retained on dried filters was determined by liquid scintillation counting in a 2450 MicroBeta2 (Revvity, Waltham MA, USA) after saturation with EcoLume liquid scintillation cocktail. Nonspecific binding was determined using 10 μM naloxone; total binding was determined in the presence of vehicle. The results presented are the mean ± SEM from three individual assays performed on three different days. Each individual assay was performed in duplicate and then averaged. The data were fitted to a one-site, non-linear regression curve (one site competition binding curve) using GraphPad Prism v9.3.

### Stimulation of GTPγ35S Binding

Agonist stimulation of [35S]guanosine5’-O-[gamma-thio]triphosphate (GTPγ35S, 1250 Ci, 46.2TBq/mmol) binding was measured. Membranes (10-20 μg of protein/tube) were incubated 1 h at room temperature in GTPγS buffer (50 mM Tris-HCl, 100 mM NaCl, 10 mM MgCl2, 1 mM EDTA, pH 7.4) containing 0.1 nM GTPγ35S, 30 μM guanosine diphosphate (GDP), and varying concentrations of fentalog. Fentalog stimulation of GTPγ35S was compared with 10 μM standard (DAMGO). The reaction was terminated by rapidly filtering through GF/C filters and washing five times with GTPγS buffer. Retained radioactivity was measured as described above. The results presented are the mean ± SEM from three individual assays performed on three different days. Each individual assay was performed in duplicate and then averaged. The data were fitted to a non-linear regression curve (sigmoidal dose response curve for agonist stimulation) using GraphPad Prism v9.3.

### In Vivo Characterization of Compounds

#### Drug Preparation for in vivo studies

Fentanyl HCl and its analogs were dissolved in sterile saline (0.9% NaCl w/v). All compounds were administered by intraperitoneal (ip) injection in a volume of 10 mL/kg of body weight. *Animals*. Male and female CD1 mice bred in-house and weighing between 25-40g at 6-8 weeks old, were used for behavioral experiments. Mice were group-housed with a maximum of 5 animals per cage in clear polypropylene cages with corn cob bedding and nestlets as enrichment. Mice had free access to food and water at all times. Animals were housed in pathogen free rooms maintained between 68-79°F and humidity between 30-70% humidity with a 12h light/dark cycle with lights on at 7:00AM. Experiments were conducted in a procedure room during the light cycle. Each mouse was used in only one experiment. Studies were performed in accordance with US National Research Council’s Guide for the Care and Use of Laboratory Animals (Council, 2011) and the ARRIVE guidelines (Kilkenny et al., 2010).

### Antinociception

#### Dose Response Curves

Antinociceptive effects were evaluated in the warm water tail withdrawal (WWTW) assay. Withdrawal latencies were determined by placing a mouse into a restrainer and immersing 2-3 cm of the tail tip into a water bath maintained at 50C. The latency to tail withdrawal or to rapidly flick the tail back and forth was recorded with a maximum cutoff time of 20 sec, to prevent tissue damage. Acute antinociceptive effects were determined using a cumulative dosing procedure. Each mouse received an injection of saline ip and then 15 min later, baseline withdrawal latencies were recorded. Following baseline determinations, increasing cumulative doses of the test compound were given ip at 15 min intervals. Fifteen min after each injection, the tail withdrawal latency was measured as described above. Data are presented as the mean ± SEM of n = 6 animals (3M, 3F) for each data point.

### Molecular Docking

Docking studies were completed using the Cryo-EM structure of the astemizole-bound hERG Channel (8ZYO). Protein preparation was conducted using the protein preparation workflow to assign bond orders, correct valences, and add missing hydrogens. In the final step of this workflow, full energetic optimization was done using the OPLS4 forcefield and the RMSD of heavy atoms was set to 0.3 Å. (Schrödinger, 2025-3d) The glide grid file was constructed with the receptor grid generating module using the centroid of the cocrystallized astemizole. Fentalogs were prepared using the LigPrep module. (Schrödinger, 2025-3c) Ionization and tautomeric states were generated between 7.2 and 7.6 using the Epik module. Specified chiralities were retained. Ligands were minimized using the OPLS4 forcefield. Docking was performed using the Glide module with the flexible ligand technique and standard precision (SP), the previously generated receptor grid, and prepared ligands. (Friesner et al., 2004; Schrödinger, 2025-3a)

### Electrostatic Surface Potential

Ligands were prepared utilizing the LigPrep functionality, with Epik, pH set to 7.4 +/-.2. (Schrödinger, 2025-3c) Following ligand preparation, single point energy calculations were conducted using the Jaguar module with theory: B3LYP-D3 and basis set: 6-31G**. (Cao et al., 2024; Schrödinger, 2025-3b) Following calculation, the electron density surface was displayed mapped from the volume of the electrostatic potential. Coloring was standardized across all fentalogs.

### Human Embryonic Kidney Cells

HEK293 cells stably expressing human hERG1a channels and human induced pluripotent stem cell-derived cardiomyocytes (hiPSC-CMs) were maintained at 37°C and 5% CO2 in a Heracell incubator (Thermo Fisher) as described previously by our laboratory (Jain et al., 2023; Ukachukwu et al., 2023). Briefly, HEK293 cells were cultured in DMEM (Invitrogen) supplemented with 10% fetal bovine serum (Thermo Fisher) and passaged every 4-5 days at 60–80% confluence.

### Human iPSC Culture

Human induced pluripotent stem cells (df19.9.11 WiCell) were cultured on Matrigel-coated plates in iPS-brew medium and differentiated into cardiomyocytes using the GiWi protocol. Cells were passaged at ∼70% confluence, and spontaneous differentiation was removed during routine culture. For cardiac differentiation, 4 × 105 cells were seeded per well of a 6-well plate and differentiated using sequential Wnt inhibition. Cardiomyocytes were maintained for 20 days before purification using the iPSC-derived cardiomyocyte Isolation Kit (Miltenyi Biotec), according to the manufacturer’s instructions. Purified cardiomyocytes were plated on Matrigel-coated PDMS membranes for 7 days before replating them on Matrigel-coated glass coverslips for patch-clamp experiments.

### Electrophysiology

Whole-cell patch clamp recordings were performed using IPA and SutterPatch (Sutter) at 37°C for hiPSC-CMs and at room temperature for HEK293 cells. Cells were perfused with extracellular solution (in mM): 150 NaCl, 5.4 KCl, 1.8 CaCl2, 15 glucose, 10 HEPES, and 1 Na-pyruvate (pH 7.4), and recordings were obtained with pipettes (2–4 MΩ) containing (in mM): 5 NaCl, 150 KCl, 3 CaCl2, 5 EGTA, 10 HEPES, and 5 MgATP (pH 7.2). Data were sampled at 10 kHz and low-pass filtered at 1 kHz, with a 10-s inter-pulse interval. Leak subtraction was performed offline using currents recorded at potentials negative to I_Kr_ or hERG1a current activation for cardiomyocytes and at –80 mV for HEK293 cells.

I_Kr_ in cardiomyocytes were isolated as E-4031-sensitive currents. For activation measurements, cardiomyocytes were depolarized from a –40 mV pre-pulse to –50 to +60 mV. Tail currents were elicited in cardiomyocytes using a single-step protocol consisting of a -40 mV pre-pulse for 1 s, a +30 mV depolarizing step for 3 s, and a -40 mV test pulse for 3 s. For hERG1 activation measurements, HEK293 cells were depolarized from –80 mV to –80 to +50 mV, in 10-mV increments. Tail currents in HEK293 cells used a -80 mV pre-pulse for 1 s, followed by a +30 mV depolarizing step for 3 s, and a -50 mV test pulse for 3 s. Peak tail currents were normalized to cell capacitance, plotted as current density versus pre-pulse potential, and fitted with the Boltzmann equation. Both HEK293 and hiPSC-CMs were perfused with the selected fentanyl and its analogs at the specified concentrations (0.1, 1, 10, and 100 µM). Maximum steady-state and tail currents were normalized to currents under vehicle conditions for each cell.

### Statistics

Statistical analyses were performed using IgorPro 8, OriginPro 2026, and Prism 10. Data were assessed for normality using the Shapiro-Wilk test and for outliers using ROUT and Grubbs’ tests before statistical analysis. Data were analyzed using Student’s t-test or Mann-Whitney test, as appropriate, or one- or two-way ANOVA with Bonferroni post hoc tests. Specific statistical tests are indicated in the corresponding figure legends. Data are presented as mean ± SEM, and statistical significance was defined as P < 0.05. Outliers were excluded only when identified by the prespecified criteria, with exclusions comprising no more than 10% of any data set. Unless otherwise indicated, n represents number of experiments across at least three independent repeats.

## Nonstandard abbreviations

hERG: human ether-a-go-go related gene
hiPSC-CMs: human induced pluripotent stem cell-derived cardiomyocytes
MOR: μ-opioid receptor

## ACKNOWLEDGMENTS

This work was supported by NIH R01HL171039 to D.K. Jones, a Samuel and Jean Frankel Cardiovascular Center Inaugural Grant to E.N. Jimenez-Vazquez, NIH T32GM140223 to A.J. Bryant, DoD Toxic Exposures Research Program HT9425-25-1-0682 to L.K Svoboda, and NIH R21DA051723 to J.P. Anand.

## Data Availability

The authors declare that all the data supporting the findings of this study are contained within the paper.

## Author Contributions

Eric N Jimenez-Vazquez: Writing - Original Draft, Writing – Review & Editing, Formal Analysis, Investigation, Data Curation. Anna Bryant: Writing - Original Draft, Writing – Review & Editing, Formal Analysis, Investigation, Data Curation. Emily Burgess: Writing – Review & Editing, Formal Analysis, Investigation, Data Curation. Saba Ghodrati: Formal Analysis, Investigation, Data Curation. Rasha Hamoudi: Formal Analysis, Investigation, Data Curation. Allyson May: Formal Analysis, Investigation, Data Curation. Abhilasha Jain: Formal Analysis, Investigation, Data Curation. Mengchu Li: Formal Analysis, Investigation, Data Curation. Laurie Svoboda: Supervision. Jessica P. Anand: Conceptualization, Methodology, Supervision, Writing – Review & Editing. David K. Jones: Conceptualization, Methodology, Writing – Review & Editing, Project Administration, Supervision, Funding Acquisition.

